# Alternative splicing signatures of social living in cichlid fish

**DOI:** 10.64898/2026.12.04.771425

**Authors:** Pol Sorigue, Alex Jordan, Walter Salzburger, Rui F. Oliveira

## Abstract

Alternative splicing (AS) expands transcriptomic and functional diversity by generating multiple isoforms from individual genes. Although AS is increasingly recognized as an important source of phenotypic variation, its contribution to natural variation in behavior remains poorly understood. Social behavior is a particularly complex phenotype, as it requires the coordinated regulation of neuronal processes underlying communication, interaction, and social decision-making; yet the role of AS in its natural diversity remains largely unexplored. Here, we investigated differential alternative splicing (DAS) and differential isoform usage (DIU) in the telencephalon and diencephalon of three closely related cichlid fishes from Lake Tanganyika that differ in social organization: the obligately solitary species *Lamprologus ornatipinnis* and two facultatively social species, *Neolamprologus multifasciatus*, and *Neolamprologus meeli*. Across both brain regions, splicing variation was substantially greater between species than between social phenotypes, indicating extensive phylogenetic divergence. Nevertheless, differential splicing associated with social phenotype converged across the two independently evolved facultatively social species, with shared differentially alternatively spliced genes enriched for synaptic transmission, neuronal connectivity, and membrane trafficking. DIU further identified isoform changes affecting protein domains, subcellular localization, protein interactions, and post-transcriptional regulation. Differentially spliced and differentially expressed genes showed minimal overlap, suggesting that AS represents a largely independent layer of molecular variation. Together, our results indicate that AS contributes both to the evolutionary diversification of social phenotypes and to their behavioral plasticity in facultative social species, providing a complementary mechanism for fine-tuning neuronal function and a potential route through which transcriptomic variation shapes behavioral diversity.

## Introduction

Behaviors are highly dynamic phenotypes that result from the complex interactions of numerous genes, tissues, and environmental inputs (Flint, 2003; Kapheim et al., 2015; Niepoth & Bendesky, 2020). To enable organisms to cope with changing environments and life stages, behavior must remain flexible, and this plasticity must be encoded within the repertoire of neurogenomic states available to the organism (Cardoso et al., 2015). Because behavioral responses can change over short timescales, gene expression has become the primary focus of genomic studies investigating variation in behavioral phenotypes. By modulating transcript abundance, gene expression provides a rapid and reversible mechanism for regulating cellular function that can be precisely controlled in both time and space to mediate responses to environmental cues or internal physiological demands. Numerous studies have linked changes in gene expression to behavioral transitions, including developmental stage (Irazábal González et al., 2024), reproductive status (Maruska & Fernald, 2011), social interactions (Grozinger et al., 2003; Oliveira et al., 2016; Toth & Robinson, 2009), and environmental challenges (Toth et al., 2010; Veilleux & Donelson, 2018). Despite its dynamic nature, gene expression also supports stable tissue differentiation and evolves alongside species, generating species- and tissue-specific transcriptomic landscapes (El Taher et al., 2021). Accordingly, behavioral plasticity is not encoded by a universal transcriptional program but must emerge from the regulatory architecture of the transcriptome of each species. These transcriptomes must therefore reconcile two demands: maintaining stable patterns of cellular identity while retaining the capacity for rapid and context-dependent behavioral responses. This dual requirement suggests that additional regulatory mechanisms are needed to expand transcriptomic and functional diversity without fundamentally altering gene regulatory networks.

Alternative splicing (AS) is a post-transcriptional mechanism that enables a single gene to generate multiple messenger RNA isoforms through differential exon inclusion, exon skipping, alternative splice-site selection, or intron retention (Marasco & Kornblihtt, 2023; McManus & Graveley, 2011; Wang et al., 2008). By expanding the coding and regulatory potential of the genome, AS greatly increases transcriptomic and proteomic diversity without requiring a proportional increase in gene number. Alternative isoforms can modify protein-coding sequences and protein function, as well as regulatory regions that influence RNA-binding protein (RBP) affinity, RNA stability, or secondary structure (Mockenhaupt & Makeyev, 2015). RNA splicing is regulated by the spliceosome together with *cis*-regulatory RNA elements and *trans*-acting RBPs, which are influenced by cellular context, transcription, and chromatin state. Through these interactions, splicing networks generate transcript repertoires tailored to temporal, environmental, and tissue-specific demands (Giudice et al., 2014; Martinez et al., 2012). AS plays a central role in coordinating tissue- and organ-specific developmental programs (for a review, see Baralle & Giudice, 2017), and certain AS patterns have been associated with specific cell types (Nguyen et al., 2016; Welch et al., 2016). However, unlike gene expression, AS profiles seem to reflect species identity more strongly than tissue or organ type, suggesting that AS is more dynamic and evolves faster than the transcriptome (Barbosa-Morais et al., 2012; Calarco et al., 2007; Harr & Turner, 2010). By expanding molecular diversity, AS can drive novel phenotypic diversity, serving as a substrate for adaptation (Bush et al., 2017; Fujikura et al., 2018; Singh & Ahi, 2022; Wright et al., 2022; Xing & Lee, 2005). Notably, gene duplication events and alternative isoform abundance are inversely correlated (Kopelman et al., 2005; Talavera et al., 2007), suggesting that gene duplication and AS represent alternative strategies for expanding functional diversity. While gene duplication is widely acknowledged as an important sources of phenotypic novelty (S. Ohno, 1970; Taylor & Raes, 2004), the contribution of AS to phenotypic novelty remains understudied. For example, head and body lice – taxonomically debated genetic variants – differ by thousands of AS variants (Tovar-Corona et al., 2015), and genetically identical polyphenic aphid females show extensive differential splicing (Grantham & Brisson, 2018). Beyond supporting evolution and functional innovation, rapid changes in spliced isoforms can also enhance phenotype plasticity by enabling organisms to produce context-dependent isoforms in response to environmental cues (Pleiss et al., 2007; Price et al., 2018; Salz, 2011; Steward et al., 2022; Wright et al., 2022). For example, in Siamese fighting fish staged fights hundreds of differential splicing events were found across different stages of the fight, suggesting a role for this mechanisms in the stress response (Vu et al., 2022).

Social behavior comprises a wide range of complex phenotypes, resulting from the coordinated action of multiple genes and molecular pathways. While numerous studies have demonstrated that changes in brain transcriptome parallel social phenotypes as well as shifts between them (e.g., Goodson et al., 2006; Robinson et al., 2008; Sorigue et al., 2026), considerably fewer have investigated the role of AS. Among those are studies that link Autism Spectrum Disorder to AS both in humans and in rodent models of the disease (Engal et al., 2024; Parikshak et al., 2016; Patowary et al., 2024; Zheng et al., 2025). For example, reduced expression of a splicing factor in mice has been shown to alter the correct splicing of microexons in many genes, eventually causing Autism Spectrum Disorder-like behavior. Furthermore, incorrect splicing of synaptic proteins has also been found to lead to disrupted social and emotional behaviors in mice (Imai et al., 2026; Lu et al., 2023). There is also some evidence that links AS to natural variation in social behavior. For example, social complexity has been positively associated with AS diversity across insects (Jia & Makino, 2026), and in mice, social interactions upregulate the expression of splicing factors in the amygdala, suggesting that AS contributes to normal social brain function (Stilling et al., 2018). In the fruit fly, male-specific splicing of the *fru* gene in females is sufficient to elicit male courtship behavior, whereas female-specific splicing in males disrupts normal courtship behavior (Demir & Dickson, 2005).

Cichlid fishes are renowned for their exceptional phenotypic diversity and repeated evolution of ecological and behavioral traits, and have, hence, been established as a prime model to study the molecular basis of social behavior (Lein & Jordan, 2021). In the adaptive radiation of cichlids in Lake Tanganyika (Ronco et al., 2021), divergent social phenotypes occur both among and within the shell-dwelling species of the tribe Lamprologini, despite broadly overlapping habitats and similar life histories (Jordan et al., 2021; Lein & Jordan, 2021). Recent studies have highlighted AS as a potential mechanism contributing to rapid diversification during cichlid adaptive radiations, with ancestral splicing repertoires providing a substrate for functional innovation and potentially facilitating adaptation (Singh et al., 2017, 2026). In the nervous system, AS has been implicated in multiple processes that may contribute to behavioral variation such as neurogenesis, neuronal differentiation, and synaptic function (Fiszbein et al., 2016; LaForce et al., 2023; Su et al., 2018; Vuong et al., 2016).

In a previous study, we characterized gene expression differences both among socially divergent shell-dwelling lamprologine species and between social phenotypes within species (Sorigue, Jordan, et al., 2026). Using the same transcriptomic dataset, we here investigate differential alternative splicing (DAS) and differential isoform usage (DIU) associated with social phenotype, both within and among species. Our study includes the obligate solitary species *Lamprologus ornatipinnis* and two facultatively group-living species, *Neolamprologus multifasciatus* and *Neolamprologus meeli*. Our previous ancestral-state reconstruction using a maximum-likelihood approach supported a solitary common ancestor and independent origins of facultative group living in the two *Neolamprologus* species (Sorigue, Jordan, et al., 2026). This evolutionary framework allows us to distinguish splicing variation associated with social phenotype from broader lineage-specific divergence and to identify patterns of AS contributing to the repeated evolution and within-species plasticity of social behavior. By combining DAS and DIU, we aim to capture complementary aspects of transcriptomic regulation, from changes in individual splicing events to shifts in the relative usage of transcript isoforms, thereby assessing how post-transcriptional regulation contributes to the evolution and plasticity of social behavior.

## Results

### Differential alternative splicing

We first compared the number of alternative splicing (AS) events detected with and without allowing novel splice junctions relative to the reference genome annotation (Nile tilapia; *Oreochromis niloticus*). Novel splicing events consistently outnumbered annotated events across all classes of AS event types, indicating that a substantial proportion of the splicing variations detected in lamprologine cichlids are not represented in the Nile tilapia genome annotation, being the enrichment of novel events particularly pronounced for retained introns (Supplementary Figure 1).

After False Discovery Rate (FDR) correction (adj. p < 0.05) and filtering for coverage and Percent Spliced In (PSI, i.e. the proportion of transcripts that include a given exon or splice junction relative to all transcripts generated from that locus) < 0.1, 2.770 DAS events across 1.314 genes were identified in the telencephalon and 4.623 events across 2.044 genes in the diencephalon. PSI differences were generally greater between species than within species, with most events showing |PSI| < 0.1 and no clear association with the phenotype among interspecific comparisons (Figure 1A). Interspecific comparisons consistently yielded more differentially spliced genes (DSGs) than intraspecific comparisons, particularly in the diencephalon, where nearly three times as many DSGs were identified (Figure 1B). Skipped exon (SE) events predominated across comparisons, while retained introns (RI) and alternative 3’ splicing site (A3SS) events were particularly frequent in interspecific diencephalon comparisons. Genes with multiple splicing event types represented a small fraction of DSGs (Figure 1B; for a full list of DAS events see Supplementary Table 1, and for DSGs see Supplementary Table 2).

**Figure 1.**
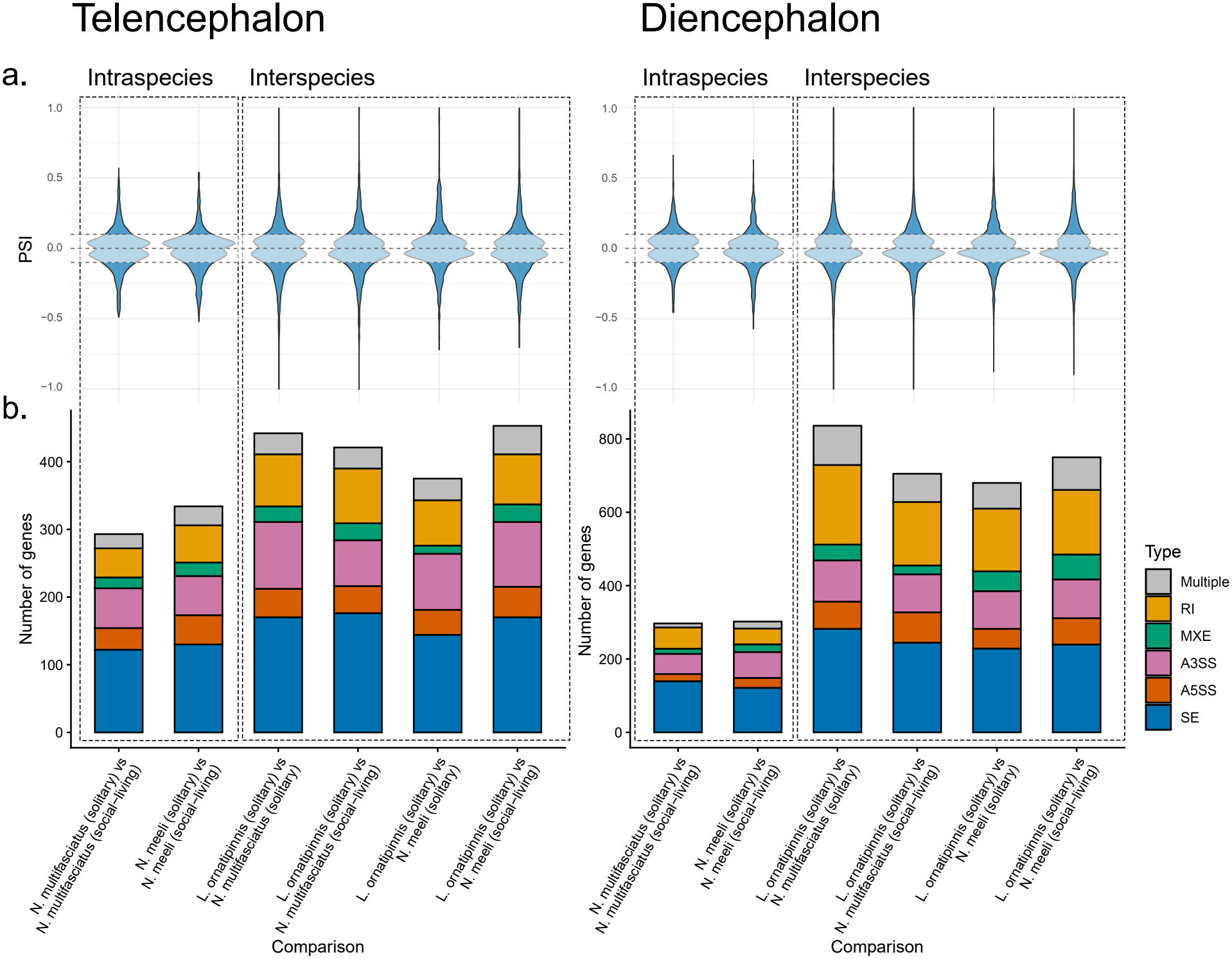
Alternative splicing differences across pairwise comparisons in the telencephalon and diencephalon. **(a)** Violin plots (top) show the distribution of event inclusion differences (ΔPSI) for all differentially spliced events detected in each pairwise comparison. Lighter segment indicates the range of events that were excluded from downstream analyses due to low PSI (|PSI| < 0.1). Positive values indicate event inclusion in social-living, and negative values indicate event inclusion in solitary **(b)** Stacked bar plots (bottom) show the number of DSGs (genes containing at least one differentially spliced event), partitioned by splicing event type: skipped exon (SE), alternative 5′ splice site (A5SS), alternative 3′ splice site (A3SS), mutually exclusive exons (MXE), retained intron (RI), and genes with multiple event types (Multiple). Pairwise comparisons are grouped into intraspecific and interspecific contrasts, as indicated by the dashed boxes. Sample sizes for each group are as follows: telencephalon: *N. multifasciatus* solitary (N = 5), *N. multifasciatus* social-living (N = 4), *N. meeli* solitary (N = 6), *N. meeli* social-living (N = 5); diencephalon: *N. multifasciatus* solitary (N = 5), *N. multifasciatus* social-living (N = 4), *N. meeli* solitary (N = 6), *N. meeli* social-living (N = 5).

#### Intraspecific comparisons: DAS signatures of social behavioral plasticity

In the telencephalon, 38 genes were differentially spliced between social phenotypes in both facultative species. These genes showed significant enrichment for processes related to cellular secretion and synaptic function (Figure 2A; Supplementary Table 3). The most strongly enriched biological processes were *secretion by cell* and *secretion* (both adj. p = 1.7e-5), driven by genes including a T-type calcium channel, two synaptic membrane exocytosis protein 1 genes, and a syntaxin-binding protein. Other enriched terms included *regulation of membrane potential* (adj. p = 7.5e-3), *neurotransmitter secretion* (adj. p = 7.5e-3), *neurotransmitter transport* (adj. p = 9.6e-3), and *chemical synaptic transmission* (adj. p = 0.036). Cellular component analysis further highlighted presynaptic structures, including the *presynaptic cytoskeleton* (adj. p = 0.016) and *presynaptic active zone* (adj. p = 0.049). Together, these results suggest that plasticity in social behavior in the telencephalon across Lamprologini species is associated with differential splicing of genes involved in synaptic transmission and neurotransmitter release.

**Figure 2.**
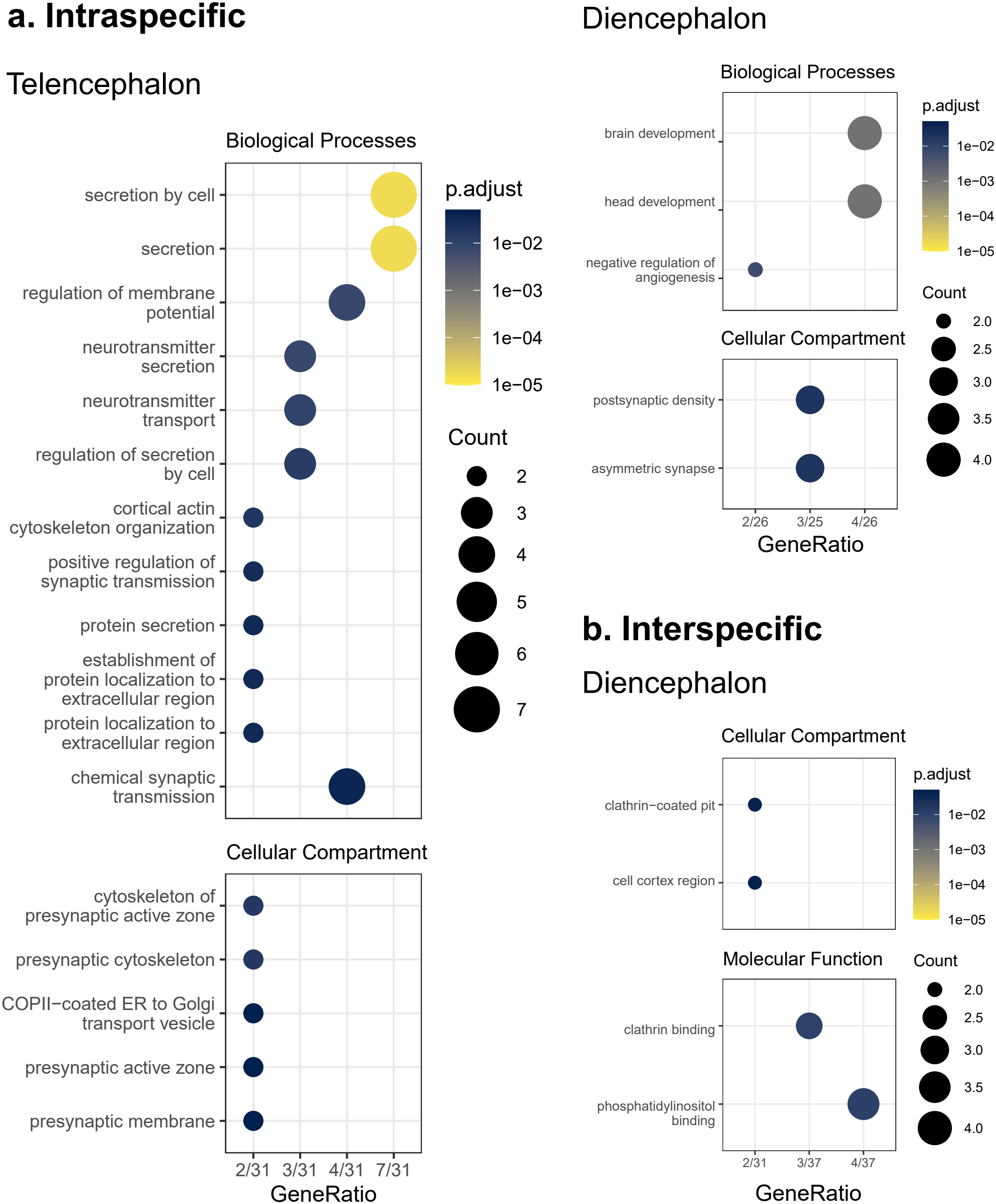
Gene ontology enrichment of differentially spliced genes in the telencephalon and diencephalon. (a) Intraspecific comparisons. Gene ontology (GO) enrichment analysis of common DSGs between social-living and solitary individuals of *N. multifasciatus* and *N. meeli* in the telencephalon and diencephalon. (b) Interspecific comparisons. GO enrichment analysis of common DSGs between *L. ornatipinnis* and the two *N. multifasciatus* and *N. meeli* social-living phenotypes in the diencephalon, excluding those genes also differentially spliced between *L. ornatipinnis* and the solitary ethotype of the facultatively social species. The telencephalon showed no interspecific functional enrichment. All genes with at least one splicing event are included, after filtering for minimum coverage of 50, FDR < 0.05 and |ΔPSI| > 0.1. Statistical significance of the GO enrichment was determined using a hypergeometric test (Fisher’s exact test). Dot size represents the number of genes associated with each GO term, while color indicates the adjusted p-value (Benjamini–Hochberg false discovery rate correction). The x-axis shows the GeneRatio, representing the proportion of genes in the tested gene set associated with each GO term. Only significantly enriched GO terms are shown.

In the diencephalon, 31 genes were differentially spliced in both intraspecific comparisons. These genes were enriched for *brain development* and *head development* (both adj. p = 1.1e-3), as well as *negative regulation of angiogenesis* (adj. p = 6.4e-3). Cellular component analysis further identified enrichment of the *postsynaptic density* and *asymmetric synapse* (both adj. p = 1.9e-2), indicating that conserved behavioral plasticity in the Lamprologini is also associated with differential splicing of genes localized to specialized synaptic compartments (Figure 2A; Supplementary Table 3).

#### Interspecific comparisons: DAS signatures of social behavior-associated evolutionary change

To identify DAS events associated with social living, we compared *L. ornatipinnis* with both social-living and solitary ethotypes of the two facultatively social species, resulting in four pairwise comparisons. We then focused on genes that were differentially spliced between the obligate solitary species and the social-living ethotype, and simultaneously not differentially spliced between the obligate solitary species and the solitary ethotype of the corresponding facultative species. In the telencephalon, 37 genes met these criteria, with no significant GO enrichment. In the diencephalon, 47 genes were identified, with enrichment for the molecular functions *clathrin binding* (adj. p = 0.01) and *phosphatidylinositol binding* (adj. p = 7.9e-3), and the cellular components *clathrin-coated pit* and *cell cortex* (both adj. p = 0.032) (Figure 2B; Supplementary Table 3). These enrichments point to an association between social-living-specific splicing and processes involved in membrane trafficking, endocytosis, and intracellular signaling (Kirchhausen et al., 2014).

#### Conserved DAS signatures of social phenotype

We next searched for DSGs that were consistently identified across all phenotypic comparisons and absent from the interspecific comparisons that did not include phenotype difference, aiming to identify AS signatures associated with social phenotype that are conserved across both phenotypic plasticity and evolutionary divergence. In the telencephalon, two genes met these criteria: a *neuronal cell adhesion molecule* (*LOC100708883*) and a *mitochondrial carrier homolog 1* (*LOC100706582*). In the diencephalon, five genes fulfilled these criteria: *methyltransferase 23* (*mettl23*), *target of Myb-like 2 membrane trafficking protein* (*tom1l2*), *actinin alpha 1* (*actn1*), *ATPase H+ transporting V1 subunit C1b* (*atp6v1c1b*), and *adhesion G protein-coupled receptor B1* (*adgrb1*).

#### Differentially spliced vs differentially expressed genes

We then inspected whether there is overlap between the DSGs and the differentially expressed genes (DEGs) identified from the same dataset (Sorigue, Jordan, et al., 2026), using thresholds of |log fold change| ≥ 1 and adjusted p-value ≤ 0.05. DSG–DEG overlap was minimal in both brain regions (Table 1). No genes were both differentially spliced and differentially expressed in the intraspecific comparisons between social-living and solitary individuals of either *N. multifasciatus* or *N. meeli*. In interspecific comparisons, overlap remained low, comprising 0.5-1.7% of DSGs in the telencephalon (2-7 genes) and 1.5-3.3% in the diencephalon (10-28 genes) (Table 1). These results indicate that AS and gene expression represent independent layers of molecular variation (Figure 3).

**Figure 3.**
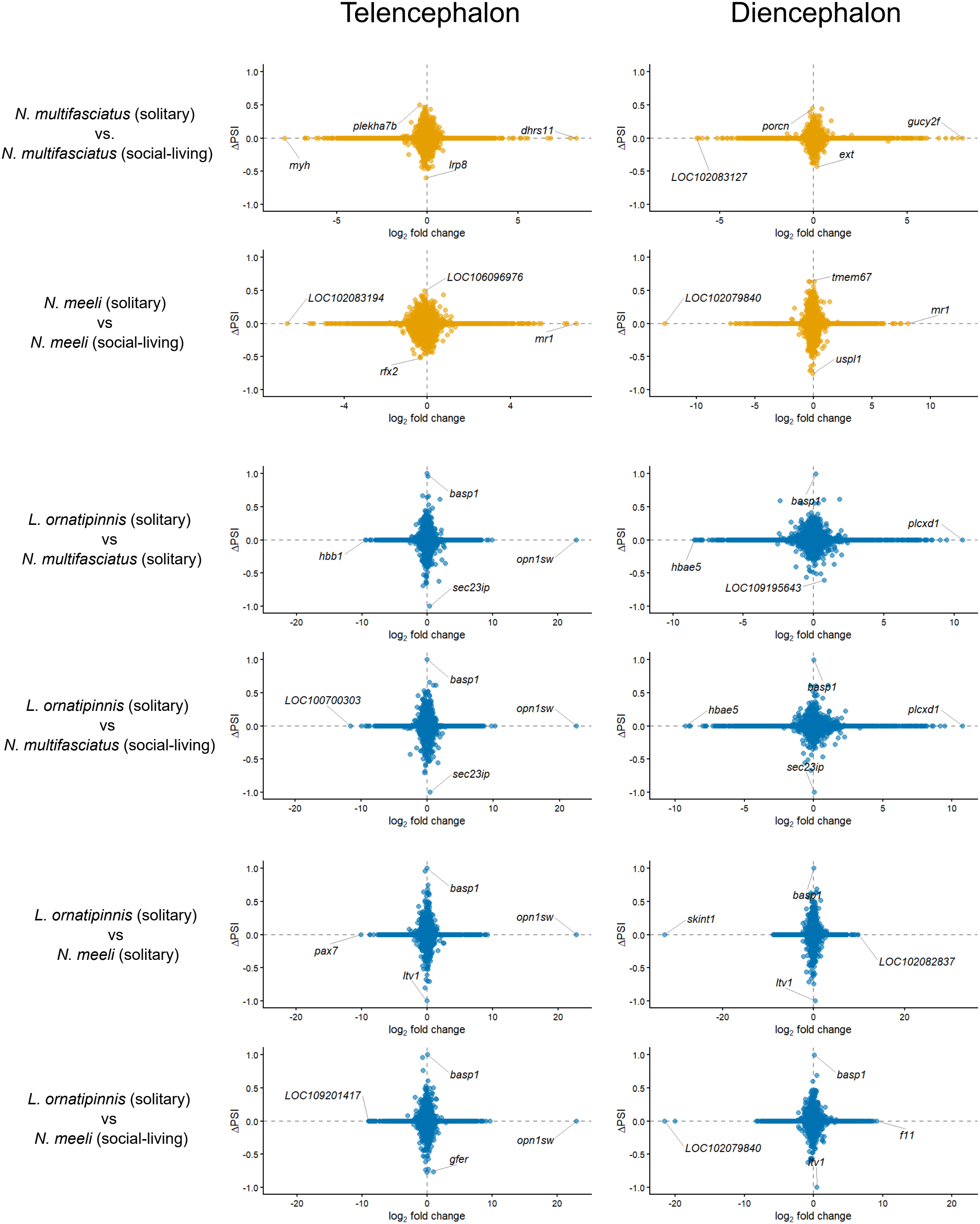
Relationship between gene expression and splicing between social phenotypes and species. Each point represents a gene, plotted according to its log fold change in gene expression (x-axis) and ΔPSI (y-axis). For genes containing multiple differential splicing events, ΔPSI was averaged across all events associated with the gene to obtain a single gene-level value. The top two rows show intraspecific comparisons between solitary and social-living individuals of *N. multifasciatus* and *N. meeli*, while the remaining rows show interspecific comparisons involving solitary *L. ornatipinnis*. All genes associated with splicing events meeting the minimum coverage threshold of 50 were included, without filtering based on ΔPSI or false-discovery rate. Dashed horizontal and vertical lines indicate no change in splicing (ΔPSI = 0) and gene expression (log fold change = 0), respectively. Positive values in log_2_ foldchange indicate higher expression in social-living and negative values indicate higher expression in solitary individuals. Positive PSI values indicate higher inclusion level in social-living and negative values indicate higher inclusion level in solitary individuals. Sample sizes for each group are as follows: telencephalon: *N. multifasciatus* solitary (N = 5), *N. multifasciatus* social-living (N = 4), *N. meeli* solitary (N = 6), *N. meeli* social-living (N = 5); diencephalon: *N. multifasciatus* solitary (N = 5), *N. multifasciatus* social-living (N = 4), *N. meeli* solitary (N = 6), *N. meeli* social-living (N = 5).

**Table 1.**
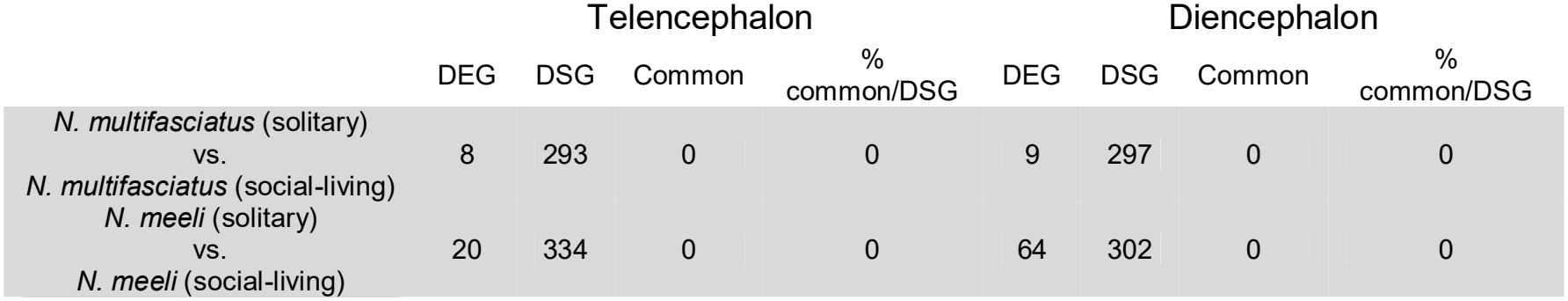
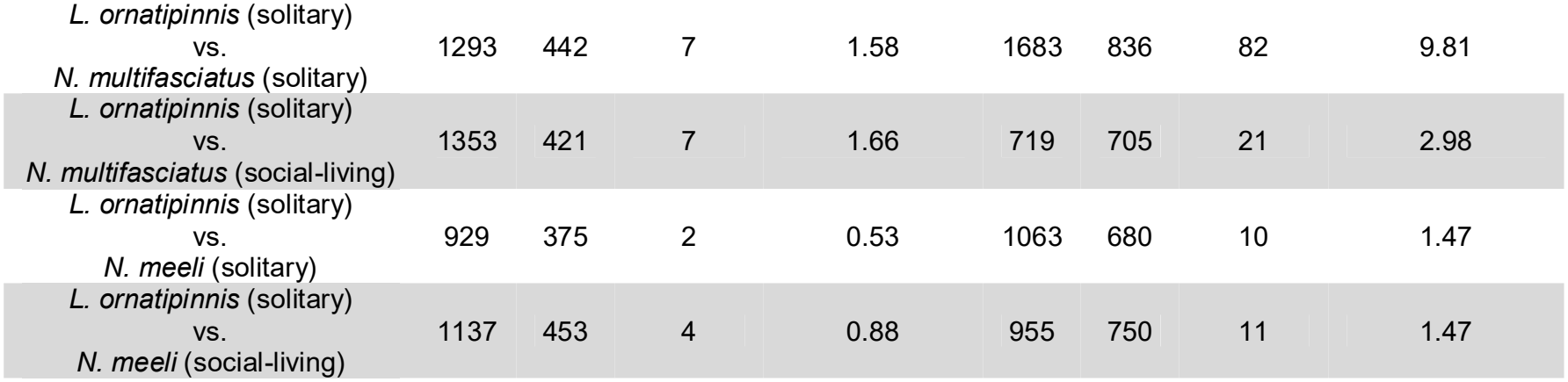
Overlap between differentially expressed and differentially spliced genes across brain regions and comparisons. The table shows the number of differentially expressed genes (DEGs), differentially spliced genes (DSGs), and genes shared between these two sets (*Common*) for each comparison in the telencephalon and diencephalon. DEGs were identified using a threshold of |log fold change| ≥ 1 and an adjusted p-value ≤ 0.05. DSGs were identified using a threshold of |PSI| ≥ 0.1 and an adjusted p-value ≤ 0.05. *% common* indicates the proportion of common genes over the total DSGs. Grey highlighting shows phenotypic comparisons, whereas white cells indicate same-phenotype interspecific comparisons.

### Differential isoform usage (DIU)

One sample belonging to the diencephalon of a *L. ornatipinnis* was removed from the analysis as it deviated more than 3 standard deviations from its own group (SD > 3.28). Principal component analysis (PCA) of transcript abundance showed partial overlap between species, with no robust clustering by social phenotype in either brain region (Supplementary Figure 2).

In the telencephalon, 21 genes displayed significant DIU (adj. p < 0.05) between phenotypes after accounting for species effects. Following two-stage testing and post hoc standard-deviation filtering, 13 genes retained at least one differentially used isoform (Supplementary Table 4). Of these, 69.2% (9 genes) involved isoform differences affecting predicted protein domains, and 61.5% (8 genes) involved untranslated region (UTR) changes. The most frequent splicing events were A3SS (five genes) and mutually exclusive exons (MXE; four genes). AS affected N-terminal signal peptides in *arylsulfatase J* (*arsj*; adj. p = 8.5e-05) and *PAXX non-homologous end joining factor* (*paxx*; adj. p = 0.026), with social individuals showing increased expression of the signal-peptide-containing *arsj* isoform (Figure 4A and 4B) and decreased expression of the corresponding *paxx* isoform. The latter also showed a predicted structural rearrangement involving an additional β-sheet and two α-helices, potentially affecting protein interactions or stability. Short functional motifs were also frequently modulated by DIU, altering predicted short linear motifs involved in protein regulation. For instance, social individuals exhibited elevated expression of an *E3 ubiquitin-protein ligase RING2-A* isoform (*LOC100700616*; adj. p = 0.016) that differs from a non-significant isoform only by three amino acids; these residues constitute a site of interaction with 14-3-3 proteins. Similarly, a single glutamine residue distinguished the *magi1* (*membrane-associated guanylate kinase, WW and PDZ domain-containing 1b*) isoforms; the social-enriched isoform possesses a MAP kinase docking motif that is absent in the alternative isoform (adj. p = 0.009). UTR remodeling was observed in six genes (*arsj*, *nlgn3*, *spryd3*, *stard10*, *ccdc88a*, and *ppp2r3b*), involving differences in UTR length, predicted RNA-binding protein (RBP) motifs, and RNA secondary structure (Supplementary Table 5). Such changes may affect transcript stability, localization, or translational efficiency.

**Figure 4.**
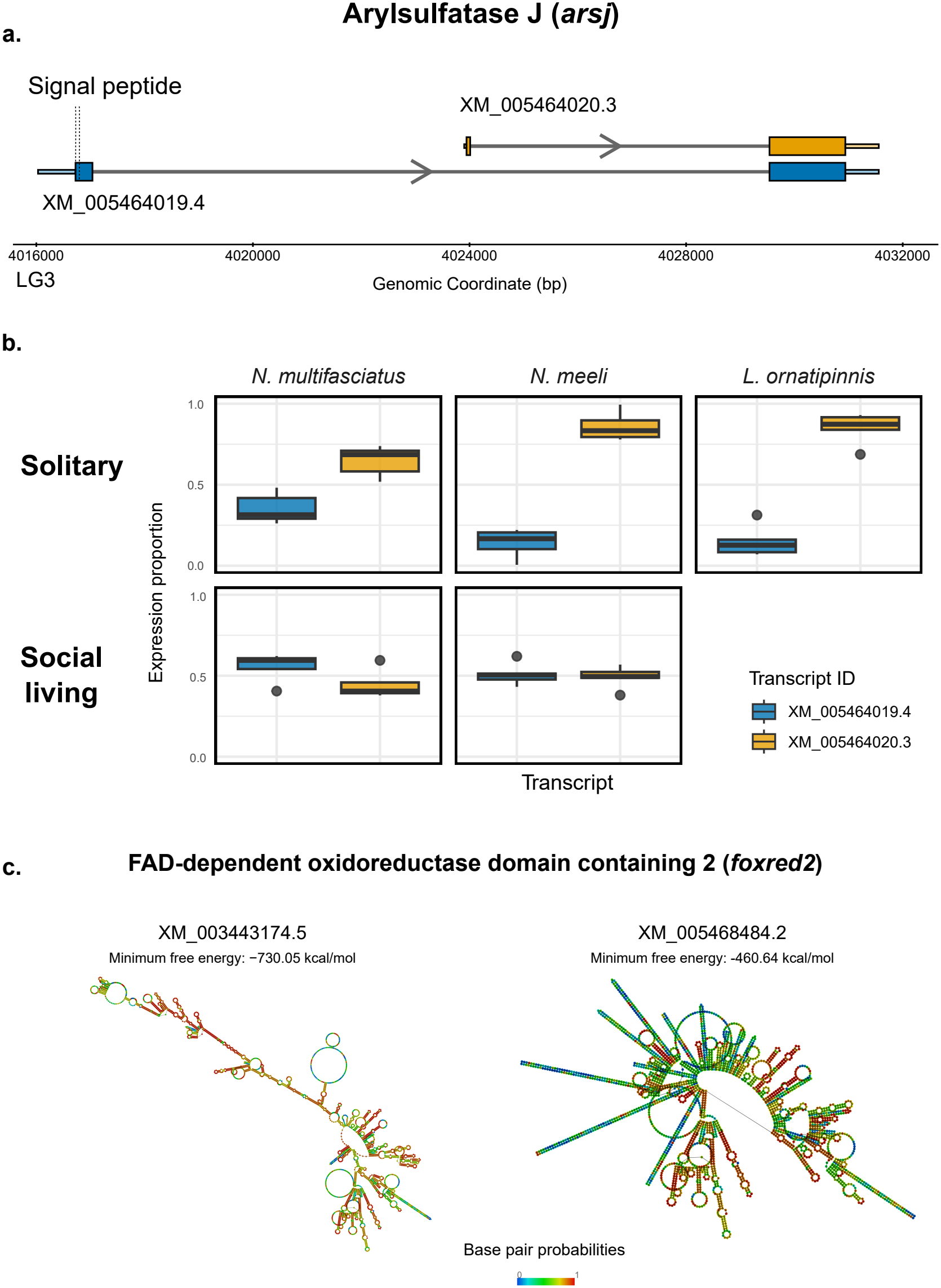
Differential isoform usage and predicted structural impact. **(a)** Transcript structure of *arylsulfatase J* (*arsj*), showing the two alternatively used transcripts (XM_005464019.4 and XM_005464020.3). DIU (adj. p = 8.5e-05) was tested using a likelihood ratio test modelling a Dirichlet-multinomial (DM) regression with DRIMSeq. Exons are represented by boxes, with coding regions and UTRs indicated by different widths, and colors indicating transcript identity. The signal peptide present in XM_005464019.4 but absent from XM_005464020.3 is highlighted. Arrows indicate transcript orientation, and the genomic coordinates are shown below. **(b)** Relative expression proportions of the two *arsj* transcripts across solitary and social-living individuals of *N. multifasciatus*, *N. meeli*, and *L. ornatipinnis*. Boxplots show the proportion of gene expression attributable to each transcript within each individual; colors indicate transcript identity. The differential usage of the two isoforms differs between social phenotypes, with social-living *N. multifasciatus* showing increased usage of the transcript containing the signal peptide. Sample sizes for each group are as follows: telencephalon: *N. multifasciatus* solitary (N = 5), *N. multifasciatus* social-living (N = 4), *N. meeli* solitary (N = 6), *N. meeli* social-living (N = 5); diencephalon: *N. multifasciatus* solitary (N = 5), *N. multifasciatus* social-living (N = 4), *N. meeli* solitary (N = 6), *N. meeli* social-living (N = 5). **(c)** Predicted centroid RNA secondary structures of two *foxred2* transcripts (XM_003443174.5 and XM_005468484.2). Despite differing by only three nucleotides in their 5′ UTRs, the transcripts exhibit markedly different predicted secondary structures and minimum free energies. The color scale represents base-pairing probabilities, with warmer colors indicating higher predicted pairing probabilities. This images were obtained from RNA fold server (http://rna.tbi.univie.ac.at//cgi-bin/RNAWebSuite/RNAfold.cgi).

In the diencephalon, 68 genes exhibited significant DIU (p < 0.05) between phenotypes, of which 37 remained significant after two-stage testing and standard-deviation filtering (adj. *p* < 0.05; Supplementary Table 4). Among these, 29 genes (78.4%) showed variation affecting predicted protein domains and 21 genes (56.8%) involved UTR changes. MXE was the dominant splicing event, occurring in 17 genes (Supplementary Table 5). AS frequently affected intrinsically disordered regions (IDRs), flexible protein segments that often mediate protein–protein interactions (Miao & Chong, 2025; Romero et al., 2006). Notable 9 genes underwent IDR regulation, including *estrogen receptor 2a* (*esr2a*, adj. p = 0.03), *glutamate receptor interacting protein 2a* (*grip2a*, adj. p = 0.034), and *adaptor related protein complex 2 subunit alpha 1* (*ap2a1*, adj. p = 0.0023), the latter being a known regulator of GABA_A_ receptor internalization (Kittler et al., 2000; Smith et al., 2012). Other functional domains were also affected by DIU. For instance, *phosphoinositide-3-kinase, regulatory subunit 1* (*pik3r1*, adj. p = 0.0016) exhibited differential inclusion of an SH3 domain, which modulates protein activation. *Synaptotagmin 7* (*syt7*, adj. p = 2.9e-4), DIU altered predicted subcellular localization through the loss of a transmembrane and extracellular domain. Additional examples included changes to GTP-binding, immunoglobulin, and calcium/lipid-binding domains. Short motifs involved in protein regulation also characterized DIU in genes such as *glutamate receptor 1* (*LOC100694014*, adj. p = 0.029), where isoforms differed by a nardilysin cleavage site ( Ohno et al., 2009), and *calcium channel voltage-dependent beta 4a subunit* (*cacnb4*, adj. p = 0.038), where the alternative isoform disrupted a C1K phosphorylation site while conferring a ubiquitin-specific protease 7-binding motif. Several genes also showed alternative 5′ UTRs with altered predicted RBP motifs and RNA secondary structures. *lrrc20* exhibited a strong isoform switch (adj. p = 2.16e-7), with the social-enriched isoform containing more predicted RBP motifs. The two *foxred2* (*FAD-dependent oxidoreductase domain containing 2*) isoforms (adj. p = 0.0014) differed by only three nucleotides in their 5′ UTRs but had markedly different predicted secondary structures (Figure 4C) and centroid free energies (−730.05 vs. −460.64 kcal/mol), suggesting potentially substantial effects on post-transcriptional regulation. Similar changes were observed in *map3k4*, *clockb*, *nlgn3*, *rnf146*, *usp54b*, and *ccdc189*.

Notably, *neuroligin 3a* (*nlgn3a*) shared a single differentially used isoform (RefSeq accession XM_025897395.1) between the telencephalon and diencephalon (adj. p = 7.6e-5 and 0.005, respectively). Intriguingly, the expression of this significant isoform was increased in social individuals within the telencephalon but reduced in the diencephalon (Supplementary Table 5).

No functional enrichment was detected among genes showing DIU. Complete statistical results are provided in Supplementary Table 4, and inferred functional effects of significant isoform usage are reported in Supplementary Table 5.

## Discussion

AS is recognized as a major source of transcriptomic and proteomic diversity (Chen et al., 2012; Nilsen & Graveley, 2010), yet its contribution to natural variation in social behavior remains poorly understood. Our study demonstrated that AS represents an important layer of transcriptomic variation associated with social behavior in cichlids. Across both brain regions – telencephalon and diencephalon – we identified substantially more differential splicing between species than between social phenotypes within species, indicating that most splicing variation reflects accumulated evolutionary divergence, while behavioral plasticity is associated with smaller and more targeted changes. Nevertheless, the recurrence of differential splicing across the two independently evolved facultatively social species revealed a conserved set of genes and functional processes associated with the social phenotype, particularly those involved in synaptic transmission, neuronal connectivity, and membrane trafficking. DIU further showed that these changes can affect diverse aspects of transcript and protein regulation, including subcellular localization, protein–protein interactions, and post-transcriptional regulation.

Both the telencephalon and diencephalon contained more DSGs in interspecific than in intraspecific comparisons, with the difference being especially pronounced in the diencephalon, and PSI likewise reached higher values across species than within. These observations agree with previous comparative studies showing that AS profiles often reflect species identity more strongly than tissue identity and may therefore evolve faster than overall gene expression (Barbosa-Morais et al., 2012; Calarco et al., 2007; Harr & Turner, 2010). Together with the similar number of DSGs found when comparing species with the same phenotype and with different phenotypes, this pattern suggests that much of the splicing landscape detect in this study reflects accumulated regulatory divergence between lineages rather than transcript-level responses to social living. This observation does not diminish the relevance of AS to behavioral plasticity, but it does indicate that plastic and evolutionary splicing signals operate at different magnitudes, with within-species behavioral plasticity relying on comparatively smaller, more targeted sets of DSGs superimposed on a much larger backdrop of species-specific splicing divergence. Notably, this splicing divergence appears largely decoupled from gene expression divergence. Across all within-species comparisons, no genes were simultaneously differentially expressed and differentially spliced, and the overlap remained minimal, consistent with previous reports of limited overlap between these layers of regulation (Dion et al., 2026; Grantham & Brisson, 2018; Vu et al., 2022). These results indicate that gene expression and AS regulate largely distinct sets of genes, probably providing complementary and independent mechanisms of molecular regulation, with AS acting as an additional layer that enhances molecular diversity without altering other components of the gene networks. Consequently, studies focusing exclusively on differential expression are likely to underestimate the extent of molecular variation associated with behavioral phenotypes.

The sets of genes differentially spliced between social and solitary phenotypes in both facultative social species converged on coherent, region-specific functional themes. In the telencephalon, genes shared between the two intraspecific comparisons were highly enriched for secretory and presynaptic processes, including regulators of synaptic vesicle exocytosis and neurotransmitter release. In the diencephalon, the shared gene set instead pointed to neurodevelopmental processes and postsynaptic organization. These results indicate that social behavior plasticity in this system is not achieved through lineage-specific splicing changes but through recurrent modulation of core synaptic transmission and connectivity machinery. This is broadly consistent with previous evidence that AS shapes behavior via synaptic function (Imai et al., 2026; Lu et al., 2023). Our results extend this framework from single genes to broader, functionally coherent gene sets, indicating that splicing-based modulation of synaptic machinery may represent a general strategy by which cichlid brains implement switches between social and solitary behavioral states.

A different signature emerged from our cross-species comparisons. The function of the genes whose splicing distinguished the social-living ethotype specifically, independent of the solitary ethotype of the same facultative species, further suggests that AS contributes to regulating neuronal membrane dynamics. In the diencephalon, this social-living-specific gene set was enriched for clathrin binding, phosphatidylinositol binding, and clathrin-coated pit components, all central to clathrin-mediated endocytosis and membrane trafficking. These pathways govern the internalization, recycling, and surface availability of neurotransmitter receptors and transporters, and synaptic transmission relies on continuous cycles of vesicle exocytosis and endocytosis to sustain normal function. Splicing-based regulation of trafficking components therefore offers a plausible mechanism by which the same underlying synaptic machinery identified above could be tuned toward a stable phenotype – influencing synaptic strength and behavioral state without requiring large changes in overall gene expression – rather than reflecting a transient plastic switch. The absence of comparable enrichment in the telencephalon for this specific contrast could be attributed true regional specialization but could equally result from a smaller and more functionally heterogeneous gene set.

A limited number of genes displayed DAS consistently across social-phenotype comparisons while remaining unchanged in same-phenotype interspecific comparisons: two in the telencephalon, including a *neuronal cell adhesion molecule* and a *mitochondrial carrier homolog*, and five in the diencephalon (*mettl23*, *tom1l2*, *actn1*, *atp6v1c1b*, and *adgrb1*). Their association with social phenotype across both plastic and evolutionary contexts, without corresponding divergence between species, makes them particularly strong candidates for conserved splicing-based mechanisms of social behavioral modulation. Several of these genes have plausible links to neuronal structure and signaling; for example, *actn1* encodes a cytoskeletal actin-crosslinking protein involved in synaptic scaffolding (Matt et al., 2018), while *adgrb1* encodes an adhesion GPCR implicated in excitatory synaptogenesis and social behavior (Parag et al., 2025; Tu et al., 2018). More broadly, the repeated association of these genes with social phenotype across independent lineages raises the possibility that splicing plasticity at these loci may have preceded and facilitated their repeated evolutionary divergence, providing a potential substrate for selection and the evolution of phenotype-associated splicing patterns.

Transcript-level analyses further illustrate how AS may influence neuronal function by modifying the cellular localization, molecular interactions, and post-transcriptional regulation of gene products. Several isoform switches identified in this study could alter where proteins act within the cell. For example, *syt7*, an important regulator of synaptic transmission (Fujii et al., 2021), showed differential usage of isoforms with distinct transmembrane and extracellular regions, potentially affecting its subcellular localization and signaling properties. Similarly, *arsj* and *paxx* in the telencephalon showed isoform differences affecting signal peptide inclusion. Although the function of *arylsulfatase J* remains poorly characterized, other arylsulfatases, including ARSC, are broadly expressed and have important roles in steroid activation (Mueller et al., 2015; Rižner & Gjorgoska, 2024). The increased usage of a predicted secreted *arsj* isoform in social-living individuals therefore raises the possibility that AS alters the extracellular availability or activity of this protein, potentially modifying signaling beyond the cell in which it is produced. AS may also reshape protein–protein interactions. Nine diencephalic protein products showed changes in intrinsically disordered regions, which are important determinants of protein interactions and regulatory function (Miao & Chong, 2025; Romero et al., 2006), while other isoform switches altered predicted interaction motifs. Finally, alternative UTR usage may influence post-transcriptional regulation, with potential consequences for transcript stability, localization, and translation. In *foxred2*, two isoforms differing by only three nucleotides were predicted to adopt markedly different RNA secondary structures and free energies (-730.05 vs. -460.64 kcal/mol), illustrating how even subtle transcript-level changes may substantially alter RNA regulation.

Taken together, these examples illustrate the diverse molecular consequences through which AS contribute to behavioral phenotypic variation. Overall, our results indicate that DIU in cichlids telencephalon and diencephalon predominantly rewires regulatory rather than catalytic potential to modulate social phenotypes. Isoform shifts can modify protein localization, expose or remove protein-interaction motifs, alter IDR properties and regulate post-transcriptional processes through changes in UTR structure. The identification of multiple isoform changes in genes involved in synaptic organization and neuronal signaling in accordance to a social phenotype, further supports the functional enrichment results linking splicing to synaptic transmission and connectivity, and suggests that AS may represent an important mechanism for fine-tuning neuronal communication underlying social behavior. Such fine-scale molecular tuning may be especially relevant in neural systems, where subtle changes in signaling dynamics can have substantial behavioral consequences.

Many studies have shown the involvement of AS in neurons in behavior modulation (Demir & Dickson, 2005; Quesnel-Vallières et al., 2016; Tomioka et al., 2016), and the present study extends this body of work by demonstrating that such splicing-based tuning is not restricted to single candidate genes or single lineages, but instead recurs across independently evolved facultatively social cichlid species, pointing to a conserved and evolutionarily robust mechanism linking transcript diversity to social behavior.

Interestingly, the diencephalon consistently exhibited stronger signatures of AS than the telencephalon, both in the total number of DSGs and in the number of genes showing DIU. This contrasts with the larger number of pathways enriched by more DSGs in the telencephalon. A similar pattern was found with gene expression with this same experiment, where the telencephalon showed a much more specific response to the phenotype than the diencephalon (Sorigue, Jordan, et al., 2026). Further studies integrating both regulatory layers will be needed to clarify whether this regional asymmetry reflects a general feature of how these two brain regions process social information.

Finally, the disagreement between the two methods used – DAS and DIU –, as previously reported (Mehmood et al., 2020), highlights that these approaches capture partially distinct aspects of transcriptome remodeling and that individual results should therefore be interpreted cautiously. Differences in their statistical frameworks and dependence on transcript annotation may contribute to the limited overlap between methods, emphasizing the importance of integrating complementary approaches when characterizing AS.

In conclusion, our results identify AS as an important layer of molecular regulation associated with social behavior in cichlid fishes. Gene expression has long dominated the study of the molecular basis of behavior, whit other layers of transcriptional regulation remaining comparatively understudied. Our results indicate that AS constitutes a substantial and largely independent source of transcriptomic variation associated with social living in cichlid fishes. Although most splicing divergence reflected long-term evolutionary separation between species, a smaller, more targeted set of genes was consistently associated with social phenotype, including several that showed convergent splicing patterns across two independently evolved facultatively social lineages. This convergence, together with the limited overlap between differential expression and splicing, indicates that AS can provide a distinct route for regulating neuronal function and behavioral phenotypes. By modulating synaptic organization and signaling, protein localization and interactions, and post-transcriptional regulation, isoform variation may allow neural systems to fine-tune function at multiple molecular levels simultaneously, from where proteins localize to how they interact and are regulated post-transcriptionally. Therefore, our findings suggest that AS contributes both to the evolutionary diversification of social phenotypes and to their molecular plasticity, providing a potential mechanism through which transcriptomic variation can contribute to behavioral diversity. We further propose coupling standard gene expression analysis with AS analysis in transcriptomic workflows, as this complementary approach can reveal regulatory variation beyond changes in transcript abundance and provide a more complete picture of the molecular mechanisms underlying phenotypic variation.

## Methods

### Animal Sampling, Tissue Collection, and RNA-Seq Processing

In this study, we used the gene expression data described in (Sorigue, Jordan, et al., 2026). These data are available in the European Nucleotide Archive (https://www.ebi.ac.uk/ena) under the study accession number PRJEB111213. Briefly, we sampled adult male cichlid fish with divergent social organizations from three shell-dwelling species in the tribe Lamprologini, near Chikonde island (8°42′43″ S, 31°05′33″ E) in October 2023. We collected one group from an obligate solitary species (*Lamprologus ornatipinnis*; n = 6), and two groups (solitary and social-living) from each of two facultative social species: *Neolamprologus multifasciatus* (solitary: n = 5; social-living: n = 4) and *Neolamprologus meeli* (solitary: n = 6; social-living: n = 5). These species’ ancestral state was most likely solitary (Sorigue, Jordan, et al., 2026), with social living evolving independently in *N. multifasciatus* and *N. meeli*. The facultative sociality of the two *Neolamprologus* species, with both solitary and social individuals within populations, further enables comparisons of the mechanisms underlying social and solitary lifestyles within and between species. A more detailed phenotypic description and phylogenetic relationships of these species are provided in (Sorigue, Jordan, et al., 2026).

For each individual, we dissected two major brain regions involved in social behavior (O’Connell & Hofmann, 2012): the telencephalon and diencephalon. Bulk RNA extraction, library preparation, and sequencing followed the protocols described in (Sorigue, Jordan, et al., 2026). Briefly, RNA libraries were prepared using the MGIEasy Fast RNA Library Prep Set v1.0 and sequenced on the MGI DNBSeq-G400 platform to generate 100 bp single-end reads. Raw sequencing reads were assessed for quality using FastQC (v0.12.1), and processed using Fastp (v0.23.4), which performs quality filtering by trimming bases with Phred scores below 15, removing reads with a high proportion of low-quality or ambiguous bases, and automatically detecting and trimming adapter sequences. FASTQ files were mapped to the Nile tilapia genome (*Oreochromis niloticus*; RefSeq accession GCF_001858045.2, female) using the STAR aligner (v2.7.11b; Dobin et al., 2013), allowing up to 10 multimapping locations per read and minimum match and score thresholds were set using *--outFilterMatchNminOverLread 0.4* and --*outFilterScoreMinOverLread 0.4*. We used the *--quantMode TranscriptomeSAM* command to enable transcript quantification compatible with downstream analyses.

Field work was carried out with approval from the Zambian Department of Fisheries, under study permits issued by the government of Zambia (No. SP260718/7-21 and SP297185/4-22) and in conjunction with memorandum of understanding MOU 101/14/11. The study species is listed as ‘least concern’ on the IUCN Red List of Threatened Species. All methods adhered to the ASAB/ABS Guidelines for the Use of Animals in Research.

All methods are reported in accordance with ARRIVE guidelines (Percie Du Sert et al., 2020).

### Differential alternative splicing

To detect DAS events, AS events were quantified using rMATS (replicate Multivariate Analysis of Transcript Splicing; version 4.3.0; Park et al., 2013). Pairwise comparisons were performed to identify differentially spliced events. In total, six comparisons were conducted: two intraspecific comparisons, one for each facultative species (*N. multifasciatus* and *N. meeli*), including both ethotypes within each species; and four interspecific comparisons, in which the obligate species *L. ornatipinnis* was compared with each group of the two facultative species.

Five types of AS events were considered in rMATS analysis: SE, alternative 5’ splice site (A5SS), A3SS, MXE, and RI. For each event, rMATS calculated the PSI, which represents the proportion of transcripts that include a given exon or splice junction relative to all transcripts generated from that locus. DAS was assessed based on the difference in PSI (ΔPSI) between the two groups being compared. To increase the reliability of detected events, only splicing events with a false discovery rate (FDR-adjusted p-value) below 0.05 and a total coverage – inclusion plus skipping junction count – greater than 50 were retained. In addition, events with an absolute PSI difference (|ΔPSI|) below 0.10 were discarded, as such small changes are generally considered to have limited biological relevance and are more likely to reflect technical or stochastic variation.

To investigate whether splice sites absent from the reference genome annotation were present in the study species, rMATS was also run using the --*novelSS* option. This option enables the detection of splice sites that are not annotated in the reference genome GTF file. Because enabling this option identified substantially more splicing events, these results were retained for all downstream analyses. Statistical significance in rMATS was estimated using its Bayesian framework, which models biological variability among replicates, and resulting p-values were corrected for multiple testing to generate FDR-adjusted p-values for each comparison. Splicing events were subsequently collapsed to the gene level, with genes containing at least one significant AS event classified as differentially spliced genes (DSGs).

Gene Ontology (GO) overrepresentation analysis was performed on sets of differentially spliced genes using the clusterProfiler R package. Functional enrichment was assessed for genes shared between the two intraspecific comparisons, representing candidate changes associated with behavioral plasticity, as well as for genes shared between the cross-species phenotype comparisons but not differentially spliced in the corresponding cross-species non-phenotypic comparisons, representing behavior-associated evolutionary change. GO enrichment was conducted across all three ontology categories (Biological Process, Molecular Function, and Cellular Component) and simplified with the *simplify* function to avoid term redundancy. Statistical significance was assessed using the Benjamini-Hochberg procedure to control the false discovery rate, with an adjusted p-value cutoff of 0.05 and a q-value cutoff of 0.2.

### Differential Isoform Usage

DIU consists of changes in the relative abundance of transcript isoforms produced from the same gene, reflecting shifts in the proportion of transcripts used rather than changes in individual splicing events. Thus, DIU and DAS capture complementary aspects of transcript regulation: while DAS identifies changes in specific splice events, DIU detects changes in the relative usage of annotated transcript isoforms within genes. Consequently, the two approaches can identify distinct, though related, transcriptomic changes (An et al., 2025; Draper et al., 2025).

### Transcript quantification

In order to implement DIU analysis using DRIMseq package (version 1.38) in R (version 4.5.2), we performed transcript quantification with Salmon (version 1.10.3; Patro et al., 2017), as recommended by DRIMseq authors (Nowicka & Robinson, 2016). A reference transcriptome was generated from the *Oreochromis niloticus* reference genome (RefSeq accession GCF_001858045.2, female) by extracting transcript sequences from the genome FASTA and corresponding GTF annotation using gffread (version 0.12.7; https://github.com/gpertea/gffread). The resulting transcript FASTA was subsequently validated and reformatted using SeqKit (version 2.8.2; https://github.com/shenwei356/seqkit/) to ensure compatibility with downstream analyses.

Salmon estimates transcript abundances through probabilistic assignment of reads to annotated transcripts and relies exclusively on the reference transcriptome, precluding the discovery of novel isoforms. However, its transcript-level abundance estimates provide the input required for robust differential transcript usage analyses (Patro et al., 2017). Salmon was run using the unsorted BAM file aligned to the transcriptome, output of STAR aligner. We enabled the fragment-level GC bias correction (*--gcBias* command) and sequence-specific bias correction (*--seqBias*). The expected fragment length distribution was specified with a mean of 190 bp (*--fldMean 190*) and a standard deviation of 40 bp (*--fldSD 40*).

Gene and transcript identifiers were based on the annotation available from the National Center for Biotechnology Information (NCBI). Throughout the analyses, genes and transcripts were identified using their corresponding NCBI Gene IDs and transcript IDs, respectively.

### PCA and outlier detection

Log(X + 1)-transformed TPM counts generated by Salmon were used to assess sample relationships and identify potential outliers. PCA was performed in R using the *prcomp* function. Outliers were identified based on the first three principal components. Within each group, z-scores were calculated for each principal component, and Euclidean distances from the group centroid in standardized principal component space were computed. Samples with distances exceeding three standard deviations from the group mean were classified as outliers. One sample from the *L. ornatipinnis* diencephalon group exceeded this threshold (3.28 SD) and was excluded from all subsequent analyses. Notably, this sample had also been detected as an outlier in the gene expression counts (Sorigue, Jordan, et al., 2026).

### Differential Isoform Usage test

Transcripts per million (TPM) values from Salmon output were scaled with the *tximport* function within the *tximport* package in R (version 1.38.2; Soneson et al., 2015), with the recommended option “scaledTPM” (Love et al., 2018). We used DRIMseq package (version 1.38; Nowicka & Robinson, 2016) in R to calculate DIU. DIU assesses whether the relative usage (i.e., proportions) of transcript isoforms within a gene differs between experimental groups. DRIMSeq models transcript-level counts using a Dirichlet-multinomial framework to account for variability in isoform proportions across samples.

We applied low-count filtering prior to DIU analysis. Transcripts were retained only if they had at least 10 counts in a minimum of four samples (corresponding to the size of the smallest experimental group) and contributed at least 10% of the total gene expression in at least four samples. In addition, genes were retained only if they had a minimum of 10 counts across all samples.

A design matrix including phenotype and species (∼ phenotype + species) was used to account for potential confounding effects. Precision parameters were estimated using *dmPrecision*, followed by model fitting with *dmFit*, and statistical significance was evaluated using *dmTest* for the phenotype of interest. Statistical testing was performed with a likelihood ratio test at two levels: (i) a gene-level test, which evaluates whether any transcript within a gene shows differential usage, and (ii) a transcript-level test, which assesses whether the relative proportion of an individual transcript changes between conditions. We used the former to identify genes displaying DIU, while the latter was used for later functional inferences of DIU. Gene- and transcript-level results were extracted, and p-values were adjusted for multiple testing using the Benjamini–Hochberg procedure. An adjusted p-value of 0.05 was set as significance threshold. To further improve control of the overall false discovery rate (OFDR), a two-stage testing procedure was applied using the stageR package, where gene-level p-values were used for screening and transcript-level p-values for confirmation (Love et al., 2018). Stage-wise adjustment (method = “dtu”, α = 0.05) was used to identify transcripts with significant differential usage while controlling overall FDR at 5%.

As an additional step to reduce false positives and further improve FDR and OFDR control, we applied a post hoc filter based on the standard deviation of transcript usage proportions across samples, following the differential transcript usage workflow of Love et al (2018). For each transcript, the proportion of transcript counts relative to the total counts of its parent gene was calculated in every sample, and the standard deviation of these proportions across samples was computed. Transcripts with a standard deviation of isoform proportions below 0.1 were considered to exhibit insufficient biological variability and were retained in the output but assigned non-significant p-values and adjusted p-values (set to 1), thereby excluding them from downstream interpretation while preserving the complete results table. We used an adjusted p-value of 0.05 as the significance threshold to pass the post hoc variance filter. This filtering criterion is independent of the experimental design, as it is based solely on the variability of transcript usage proportions across all samples, thereby removing transcripts with negligible biological variation that are unlikely to represent meaningful differential transcript usage while improving FDR and OFDR control.

### Functional Characterization of Differential Isoform Usage

To infer the biological impact of DIU using the transcript-level statistical results, we combined several computational approaches to characterize differences at both the nucleotide and protein levels. Analyses were restricted to transcripts that passed the low-count filtering criteria described above; isoforms with insufficient expression were excluded. We evaluated each significantly differentially used isoform for the presence of premature STOP codons and assessed whether the sequence contained a valid protein-coding region divisible by three. We then examined how the nucleotide sequence of each significant isoform differed from its most similar non-significant counterpart. When protein-coding sequences were conserved, we focused on identifying differences in functional elements. Protein domains were assessed using InterPro annotations, while smaller regulatory or functional motifs were analyzed using the ELM resource (http://elm.eu.org/). To further investigate structural implications, we used AlphaFold (https://alphafoldserver.com/) to predict protein structures and ChimeraX (version 11; Meng et al., 2023) for structural comparison between isoforms. Additionally, RNAfold (http://rna.tbi.univie.ac.at/cgi-bin/RNAWebSuite/RNAfold.cgi) was used with default parameters to predict RNA secondary structure and calculate minimum free energy values, allowing assessment of potential structural changes that could affect transcript function. Finally, we used AtTRACT database (https://attract.cnic.es/) to quantify predicted RNA-binding protein motifs within the 5’UTR of the RNA molecule.

## Acknowledgements

The authors thank Dr. Magda C. Teles for her guidance and assistance during the brain dissections. We are grateful to the Genomics Facility of the Gulbenkian Institute for Molecular Medicine (GIMM) for sequencing support and technical assistance. We also thank Max Haberbosch, Paul Nuehrenberg, Shun Satoh, and Ryoichi for their valuable help with the collection of underwater individuals and their enthusiasm and support throughout the sampling process.

## Funding

This work was supported by GIMM-CARE (funded by the European Union under grant agreement No. 101060102. GIMM-CARE is co-funded by the Portuguese Government, the Foundation for Science and Technology (FCT), ARICA – Investimentos, Participações e Gestão, Jerónimo Martins, the Gulbenkian Institute for Molecular Medicine, and CAML – Lisbon Academic Medical Centre) [doi.org/10.3030/101060102], and by national funds through FCT, the Portuguese Foundation for Science and Technology, under the Associate Laboratory programme (LA/P/0082/2020) [doi.org/10.54499/LA/P/0082/2020], under the R&D Unit funding programme (UID/06357/2025) [doi.org/10.54499/UID/06357/2025], and under the research projects in all scientific domains funding scheme [PTDC/BIA-COM/3068/2020 (doi: 10.54499/PTDC/BIA-COM/3068/2020) and 2023.17326.ICDT (doi: 10.54499/2023.17326.ICDT)] awarded to R.F.O. This work was also supported by the Swiss National Science Foundation (SNSF). P.S. was supported by a PhD fellowship within the FCT Grant PTDC/BIA-COM/3068/2020. A.J. was supported by the Max Planck Institute of Animal Behavior.

## Data Availability Statement

All raw sequencing data have been deposited in the European Nucleotide Archive (ENA; https://www.ebi.ac.uk/ena/browser/home) under the study accession number PRJEB111213. Splicing events files obtained with rMATS and transcript abundance files obtained with Salmon were deposited in Zenodo (DOI: 10.5281/zenodo.19852249). Custom scripts developed for data processing and analysis are available at https://github.com/psorigue/Alternative-Splicing-Group-Living, with a permanently archived version accessible via Zenodo (DOI: 10.5281/zenodo.21910197).

## Authors contributions

**Pol Sorigue**: Conceptualization, Methodology, Software, Formal analysis, Investigation, Writing – Original draft, Visualization.

**Alex Jordan**: Investigation – Field work and Sampling, Resources, Writing – Review and editing.

**Walter Salzburger**: Conceptualization, Writing – Review and editing.

**Rui Oliveira**: Conceptualization, Resources, Writing – Review and editing, Supervision, Project administration, Funding acquisition.

## Competing interests

The authors declare no competing interests.

## Notes

https://zenodo.org/records/19852249

### Competing Interest Statement

The authors have declared no competing interest.

