## Supplementary Figures for "Alternative splicing signatures of social living in cichlid fish"

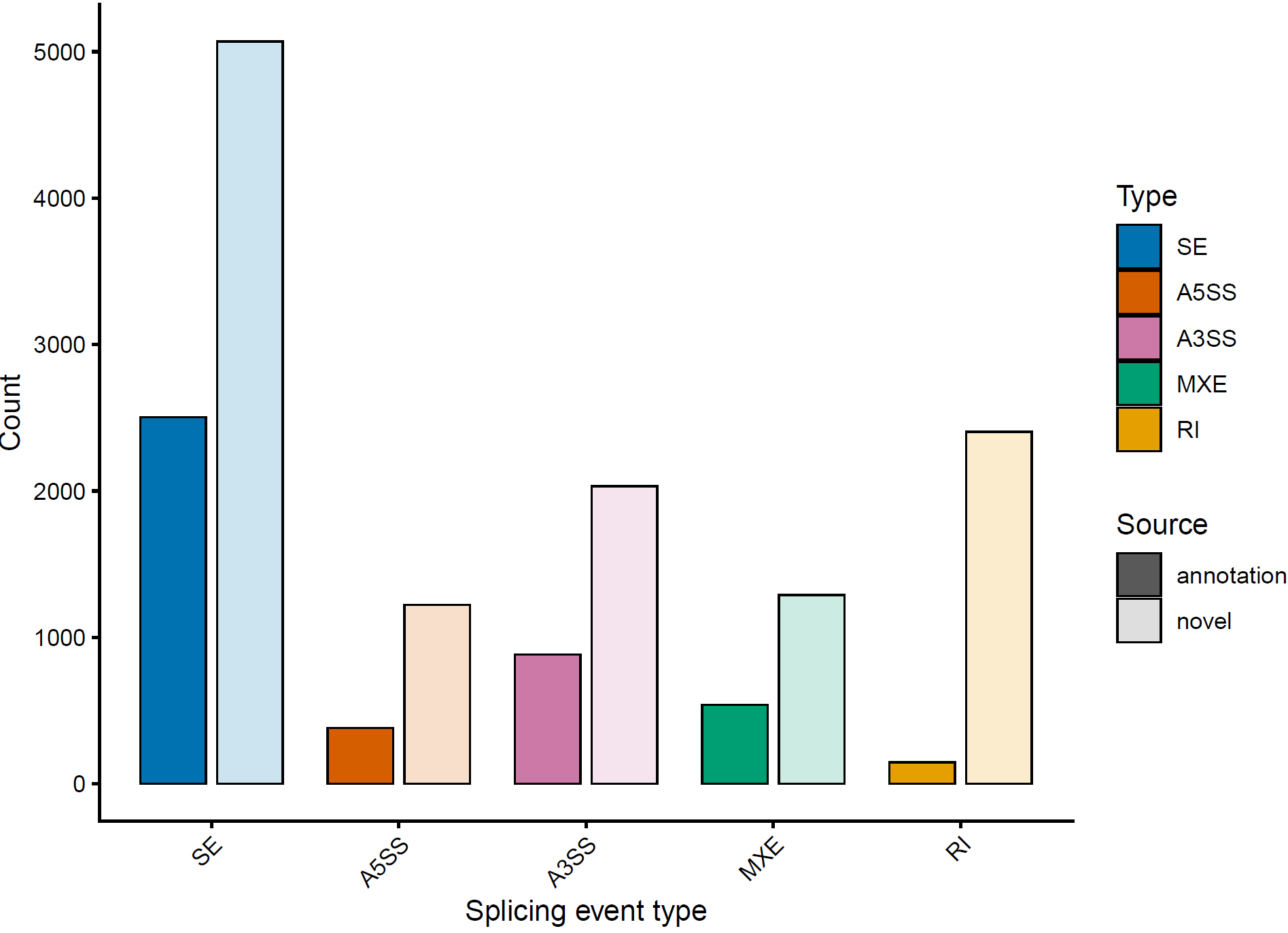

**Supplementary Figure 1. Distribution of alternative splicing event types.** Bar plot showing the number of detected alternative splicing events across pooled telencephalon and diencephalon grouped by event type: skipped exon (SE), alternative 5′ splice site (A5SS), alternative 3′ splice site (A3SS), mutually exclusive exon (MXE), and retained intron (RI). For each event type, events are classified as annotated (dark bars) – events present in the current Nile tilapia (*Oreochromis niloticus*) genome annotation – or novel (light bars) – events not present in the annotation. Novel events outnumbered annotated events across all splicing classes, with SE representing the most prevalent event type and A5SS the least abundant. RI events exhibited the greatest enrichment of novel relative to annotated events.

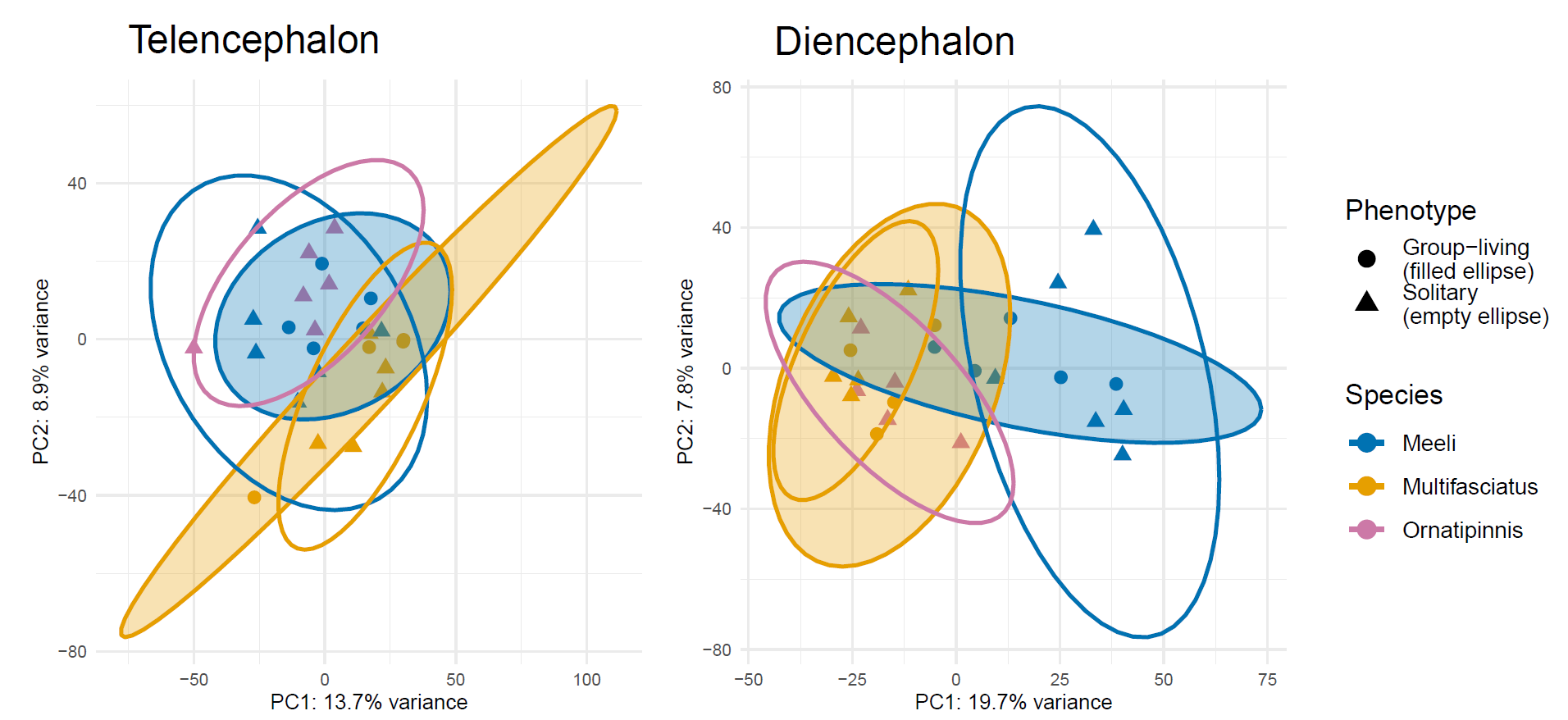

**Supplementary Figure 2. Principal component analysis of gene expression across brain regions, species, and phenotypes.** Principal component analysis (PCA) of transcript abundances in the diencephalon (left) and telencephalon (right), obtained with Salmon software. Each point represents an individual sample, colored by species (*N. meeli*, *N. multifasciatus*, and *L. ornatipinnis*) and shaped by phenotype (circles: group-living; triangles: solitary). The first two principal components (PC1 and PC2) are shown, with the percentage of variance explained indicated on each axis. Ellipses represent the 95% confidence intervals for each species group; filled ellipses correspond to group-living individuals, and open ellipses correspond to solitary individuals. Sample sizes for each group are as follows: telencephalon: *N. multifasciatus* solitary (N = 5), *N. multifasciatus* social-living (N = 4), *N. meeli* solitary (N = 6), *N. meeli* social-living (N = 5); diencephalon: *N. multifasciatus* solitary (N = 5), *N. multifasciatus* social-living (N = 4), *N. meeli* solitary (N = 6), *N. meeli* social-living (N = 5).
